# A reference genome assembly for *Quercus pyrenaica* Willd

**DOI:** 10.64898/2026.12.27.776959

**Authors:** F. Couturier, C. Cravero, I. Lesur, J. Confais, E. Belmonte, L. Piat, W. Marande, C. Rellstab, M. Valbuena-Carabaña, E. Saez-Laguna, L. Duvaux

## Abstract

We present a chromosome-scale reference genome of *Quercus pyrenaica* (Fagaceae; Fagales; Magnoliopsida), assembled from 39× PacBio HiFi reads and reference-guided scaffolding. Each haplotype comprised 12 chromosomal pseudomolecules, spanning 816.0 Mb in haplotype 1 and 804.8 Mb in haplotype 2 with an additional 29.4 Mb and 11.1 Mb of further unplaced sequences, respectively. BUSCO completeness reached 98.3% and 98.2% for haplotypes 1 and 2, respectively. Structural annotation of the complete assemblies yielded 51,882 predicted proteins in haplotype 1 and 46,482 in haplotype 2. Transposable element annotations covered 54.35% of the chromosomal sequence of haplotype 1. We also assembled and annotated a 161,177-bp circular chloroplast genome. This assembly provides a resource for genomic and evolutionary studies of *Q. pyrenaica*, an understudied member of the hybridizing white oak species complex.

**Taxonomy:** Lineage cellular organisms; Eukaryota; Viridiplantae; Streptophyta; Embryophyta; Tracheophyta; Spermatophyta; Magnoliopsida; Eudicotyledons; Gunneridae; Pentapetalae; Rosids; Fabids; Fagales; Fagaceae; Quercus.

EBI : txid453298

*Quercus pyrenaica* Willd. 1805 (Willdenow)

## Background

European forests are experiencing increasing pressure from recurrent droughts and heatwaves, leading to widespread decline in both coniferous and deciduous tree populations, including European white oaks (Bratu et al., 2025; Knutzen et al., 2025). In the context of ongoing climate warming and northward shifts of suitable climatic envelopes, transferring genetic resources (species or populations) from southern to northern regions may enhance forest adaptive capacity (Kremer et al., 2014). In this context, forest management strategies are increasingly exploring assisted migration/gene flow for the deployment of species/populations better adapted to projected future climatic conditions (Aitken & Bemmels, 2016; Chakraborty et al., 2024). Population and landscape genomic analyses can inform such forest management strategies (Rellstab et al., 2021), but their ability to do so depends on the availability of comprehensive genomic resources, such as high-quality reference genome assembly (Ellegren, 2014).

*Q. pyrenaica* Willd. (2n=2x=24) belongs to the section *Quercus* of the *Quercus* genus, which also includes other widespread European white oaks such as *Q. robur, Q. petraea,* and *Q. pubescens* (Hipp et al., 2020). It has an Atlantic–Mediterranean distribution, extending mainly across the Iberian Peninsula, southwestern France, and northern Morocco (Figure 1). *Q. pyrenaica* occurs in the transition zone between temperate and Mediterranean climates, where populations experience strong seasonal contrasts, including summer drought (Hernández-Santana et al., 2008; Nieto Quintano et al., 2016). Access to water in deeper soil layers can help the species withstand these dry periods, but low water availability limits its occurrence in the driest parts of the Mediterranean region. The species often grows on sandy soils over siliceous substrates.

**Figure 1.**
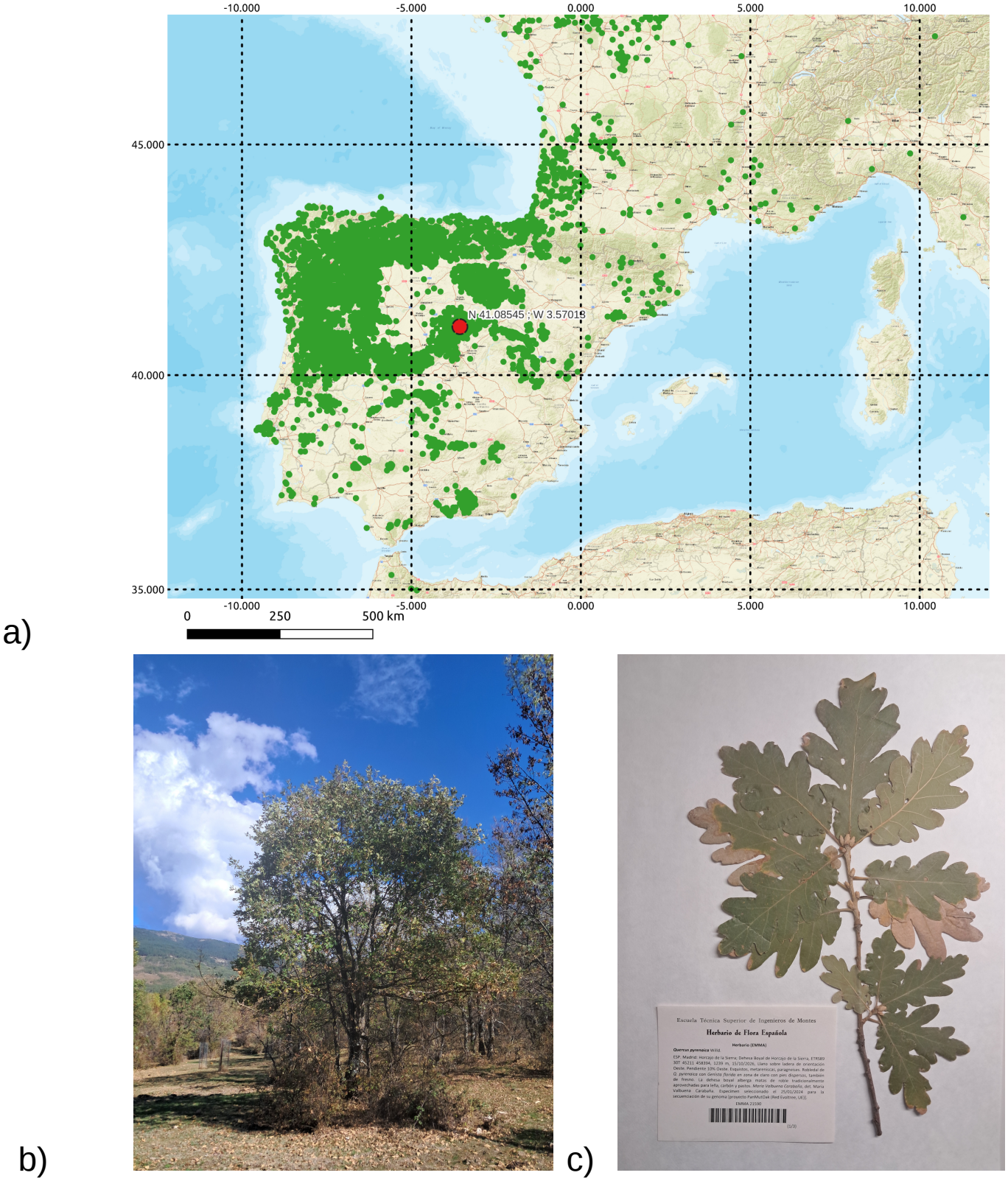
(a) Georeferenced GBIF occurrence records (green dots; n = 38,759) and the sampling location of QpyrPM (red dot). (b) The sequenced tree at Horcajo de la Sierra, photographed on October 15, 2026. (c) Herbarium voucher EMMA 21590, deposited in the Herbario de Flora Española (EMMA).

The geographical distribution range of *Q. pyrenaica* overlaps locally with those of *Q. faginea, Q. robur*, *Q. petraea*, and *Q. pubescens*, creating opportunities for interspecific gene flow. Indeed, natural hybridization among these species has been documented despite their genetic differentiation and partial reproductive barriers (González-Carrera et al., 2025; Lepais et al., 2009; Leroy et al., 2017). Such networks of species that remain distinct despite interspecific gene flow are termed syngameons (Cannon & Petit, 2020). The existence of such a syngameon, together with the genetic exchanges it allows, can provide opportunities for adaptive introgression (Leroy et al., 2020). However, genetic exchanges involving *Q. pyrenaica* appear more rare than among other European white oaks, potentially due to differences in flowering phenology and restricted sympatry (Kremer et al., 2024). Furthermore, climate-driven shifts in species distributions could modify existing contact zones and, consequently, opportunities for hybridization and introgression. Understanding these processes, both past and future, requires genomic resources that allow the fine characterization of interspecific gene flow and the identification of genomic regions involved in adaptation and reproductive isolation. Here, we present an annotated, haplotype-resolved chromosome-scale genome assembly of *Q. pyrenaica*, together with an annotated chloroplast genome, providing a resource for evolutionary studies within the European white oak species complex.

## Results

We generated a PacBio HiFi–based, chromosome-scale diploid reference genome assembly for *Q. pyrenaica*, comprising two haplotypes *in silico* scaffolded into 12 chromosomes each, with an average sequencing depth of ∼39X and high assembly and annotation completeness (assembly BUSCO scores of 98.3% and 98.2% complete genes for haplotypes 1 and 2, respectively).

### Sequencing data, genome assembly and quality assessment

Sequencing was performed from one individual collected in central Spain, in the north of Madrid region (Figure 1). In total, 1,820,767 HiFi reads were produced, yielding 30.7 Gb of sequence data and an approximate sequencing depth of 39X, assuming a haploid genome size of ∼783 Mb as estimated by a GenomeScope k-mer analysis. The contig-level assemblies produced 495 contigs for haplotype 1 and 150 contigs for haplotype 2 (Table 1). The L50 values were 15 for haplotype 1 and 14 for haplotype 2, while the N50 values reached 20.1 Mb and 16.8 Mb, respectively. Each haplotype was subsequently scaffolded into 12 chromosome-scale sequences using a reference-guided approach implemented in RagTag (Alonge et al., 2022), with the *Quercus robur* reference assembled from the data underlying dhQueRobu3.1 (Table 2 and Figure 2). A total of 76 contigs were anchored in haplotype 1 and 87 contigs in haplotype 2 (Table 1). Although 84.6% and 42.0% of the contigs remained unplaced on the 12 chromosomes in haplotypes 1 and 2, respectively, they accounted for only 3.48% and 1.36% of the total assembly length. These contigs, hereafter referred to as “unplaced sequences”, were concatenated into Chr0 by RagTag in each haplotype. The final assembly sizes reached 816.0 Mb for haplotype 1 (845.4 Mb including unplaced sequences) and 804.8 Mb for haplotype 2 (815.9 Mb including unplaced sequences).

**Figure 2.**
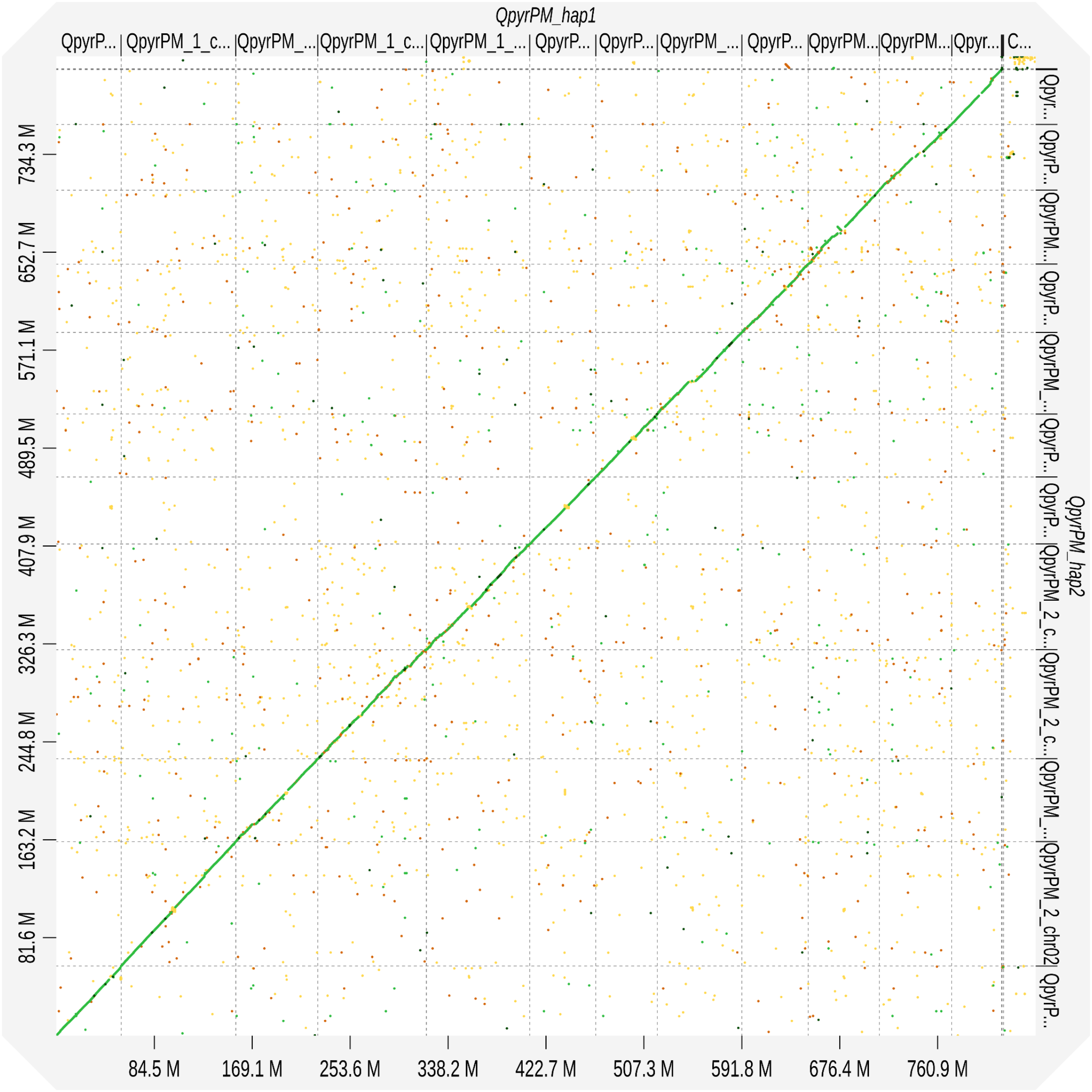
D-GENIES dotplot comparing the two *Q. pyrenaica* haplotype assemblies. Haplotype 1 (target) is shown on the horizontal axis and haplotype 2 (query) on the vertical axis. Axes show cumulative sequence coordinates in megabases (M), with dashed lines delimiting sequence groups. Coloured segments represent alignments, with colours indicating alignment identity.

**Table 1.**
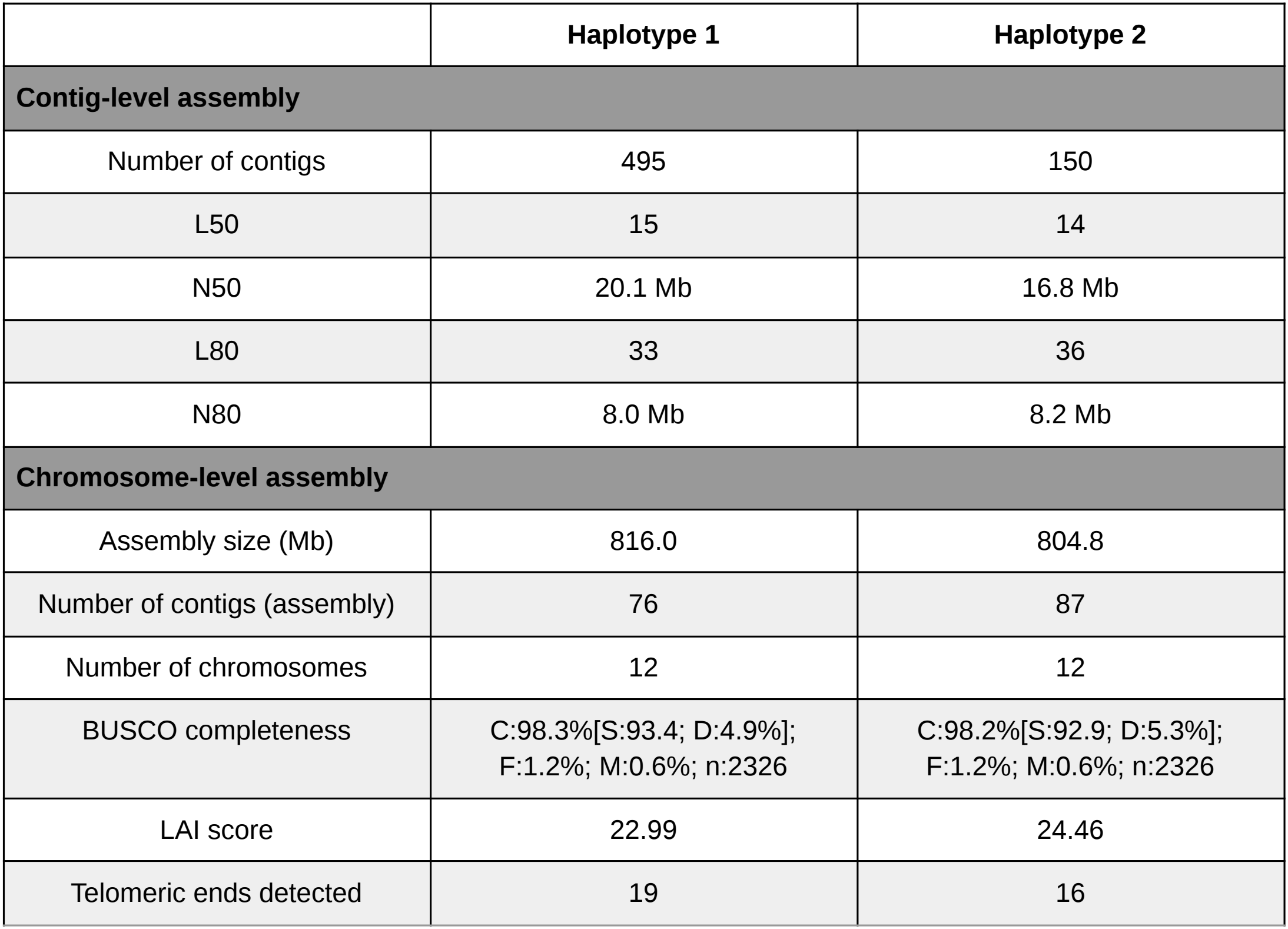
Genome assembly characteristics and quality indicators for the *Q. pyrenaica* reference assembly. Contig statistics, BUSCO, LAI and telomeric-end counts were obtained from the complete contig sets before reference-guided scaffolding.

**Table 2.** Chromosome-level assembly and annotation statistics for *Q. pyrenaica* haplotypes 1 (H1) and 2 (H2). Chromosome sequence lengths include all bases; GC content is calculated from A, C, G and T bases. Gene counts include both protein-coding and non-coding RNA genes, and gene density is expressed as genes per megabase. TE coverage is the percentage of chromosome bases covered by at least one TE annotation and is reported for H1 only.

| **Chromosome** | **Haplotype 1 length (bp)** | **Haplotype 2 length (bp)** | **Haplotype 1 GC content (%)** | **Haplotype 2 GC content (%)** | **No. of genes H1** | **No. of genes H2** | **No. of genes/Mb H1** | **No. of genes/Mb H2** | **TE coverage H1 (%)** |
|---|---|---|---|---|---|---|---|---|---|
| **chr1** | 55,919,644 | 58,003,634 | 35.86 | 36.21 | 3,261 | 3,401 | 58.32 | 58.63 | 53.66 |
| **chr2** | 98,970,163 | 103,629,708 | 35.77 | 35.78 | 6,400 | 6,539 | 64.67 | 63.10 | 54.82 |
| **chr3** | 70,799,900 | 69,048,830 | 35.32 | 35.22 | 4,276 | 4,188 | 60.40 | 60.65 | 54.98 |
| **chr4** | 93,794,883 | 90,854,157 | 35.28 | 35.32 | 5,510 | 5,315 | 58.75 | 58.50 | 58.13 |
| **chr5** | 89,197,981 | 88,104,642 | 35.42 | 35.33 | 6,434 | 5,675 | 72.13 | 64.41 | 57.06 |
| **chr6** | 57,005,283 | 55,800,853 | 35.65 | 35.60 | 3,541 | 3,521 | 62.12 | 63.10 | 51.81 |
| **chr7** | 53,135,140 | 52,481,291 | 35.45 | 35.51 | 3,220 | 3,335 | 60.60 | 63.55 | 50.50 |
| **chr8** | 72,993,896 | 67,942,068 | 35.43 | 35.61 | 4,542 | 4,607 | 62.22 | 67.81 | 51.63 |
| **chr9** | 57,300,059 | 56,945,215 | 35.19 | 35.31 | 3,838 | 3,801 | 66.98 | 66.75 | 53.99 |
| **chr10** | 61,400,542 | 61,578,635 | 35.38 | 35.51 | 3,646 | 3,663 | 59.38 | 59.48 | 54.78 |
| **chr11** | 62,495,172 | 54,766,259 | 35.58 | 35.37 | 3,815 | 3,584 | 61.04 | 65.44 | 55.79 |
| **chr12** | 43,001,036 | 45,632,329 | 35.58 | 35.81 | 2,860 | 2,986 | 66.51 | 65.44 | 49.75 |

Both haplotypes showed high contiguity and similar assembly statistics, indicating consistent assembly quality and a high degree of chromosomal completeness (Table 1). BUSCO analyses using the eudicots_odb10 database (Table 1) reported 98.3% complete BUSCOs in haplotype 1 (93.4% single-copy and 4.9% duplicated genes), and 98.2% complete BUSCOs in haplotype 2 (92.9% single-copy and 5.3% duplicated genes). K-mer completeness was 77.50% for haplotype 1 and 76.99% for haplotype 2, and reached 99.30% when both haplotypes were considered together. The quality of our assemblies was further supported by high LTR Assembly Index (LAI) scores of 22.99 for haplotype 1 and 24.46 for haplotype 2, indicating accurate reconstruction of LTR retrotransposons in repeat-rich regions. Telomeric repeats were detected at 19 contig ends in haplotype 1 and 16 contig ends in haplotype 2. Merqury 21-mers analyses estimated consensus quality values (QV) of 64.02 and 72.84, corresponding to estimated base-level error rates of 3.97 × 10⁻⁷ and 5.19 × 10⁻⁸, for haplotypes 1 and 2, respectively.

GenomeScope estimated genome-wide heterozygosity at 1.9% from read-based k-mer frequencies, which capture the effects of both substitutions and structural variants. A complementary analysis of the alignment between the two haplotypes identified 5,191,804 SNPs across 516,121,816 aligned bases, yielding a substitution divergence of 1.006%. The aligner omitted not reliably aligned regions, and the resulting alignment covered 63.25% of haplotype 1 and 64.10% of haplotype 2 (Figures 3f & 3g). Overall GC content was 35.49% and 35.54% in haplotypes 1 and 2, respectively (Figures 3d & 3e).

**Figure 3.**
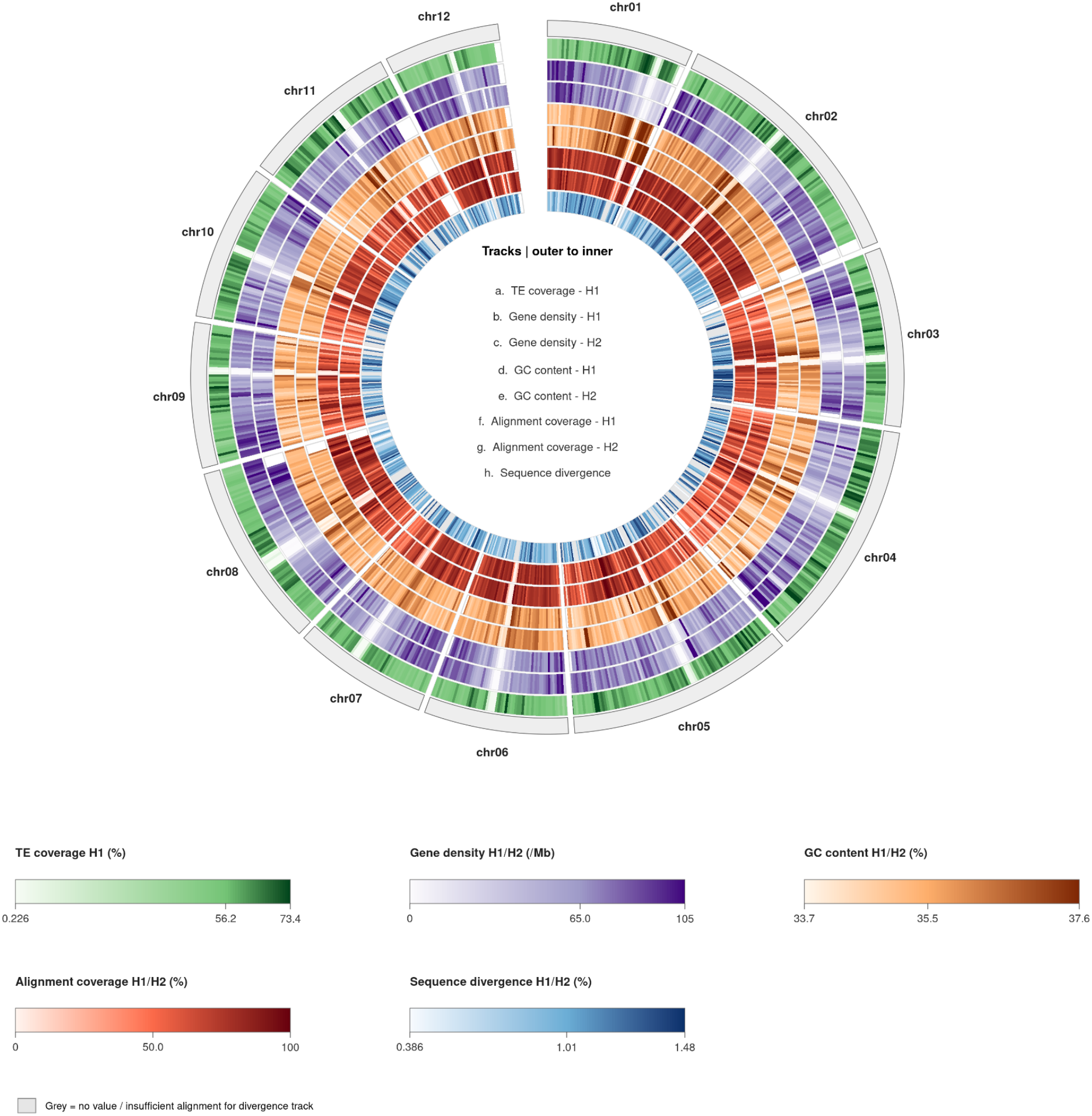
Chromosome-wide genomic features of *Q. pyrenaica* haplotypes 1 (H1) and 2 (H2) in non-overlapping 1-Mb sliding windows. From outer to inner, the first tracks show TE coverage in H1 (%), gene density in H1 and H2 (genes/Mb), and GC content in H1 and H2 (%). The subsequent tracks compare the assemblies, showing alignment coverage of each haplotype by the other (%) and sequence divergence in H1 coordinates (%). Divergence measures A/C/G/T substitutions relative to aligned H1 sequence, excluding indels and ambiguous calls. Each haplotype retains its own coordinates on a common chromosome axis. Grey indicates missing values or divergence masked when alignment coverage is below 50% of the H1 window.

In addition to the nuclear genome, we assembled a single circular chloroplast chromosome of 161,177 bp with a GC content of 36.83% (Figure 4).

**Figure 4.**
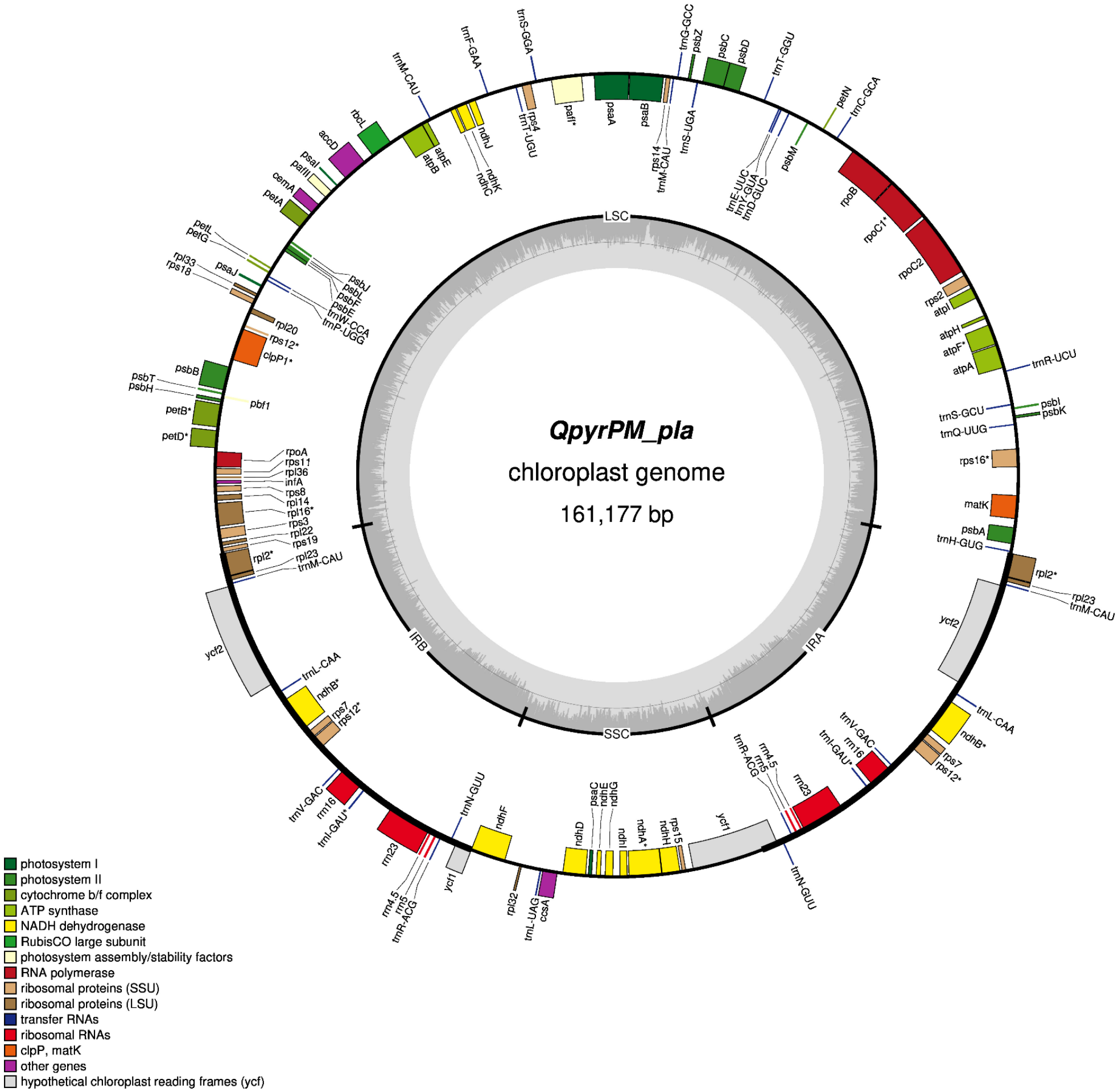
Annotated circular chloroplast genome of the sequenced *Q. pyrenaica* individual (QpyrPM; 161,177 bp). Gene features are labelled around the circle, with colours indicating the functional categories. The inner ring shows the large single-copy region (LSC), small single-copy region (SSC), inverted repeats (IRA and IRB) and GC composition. Asterisks mark intron-containing genes.

### Structural and functional annotations

Transposable element (TE) annotations covered 443.5 Mbp (54.35%) of the 816 Mbp assigned to the 12 chromosomes of haplotype 1 (Table 2; Figures 3 and 5). Copia, Gypsy and L1 annotations covered 9.18%, 8.02% and 4.53% of chromosome length, respectively. Completely unclassified TE annotations and overlaps between superfamily categories accounted for 21.09% and 0.16%, respectively. A total of 3,606 TE families were represented by 1,134,880 TE annotations comprising 1,296,621 aligned fragments.

**Figure 5.**
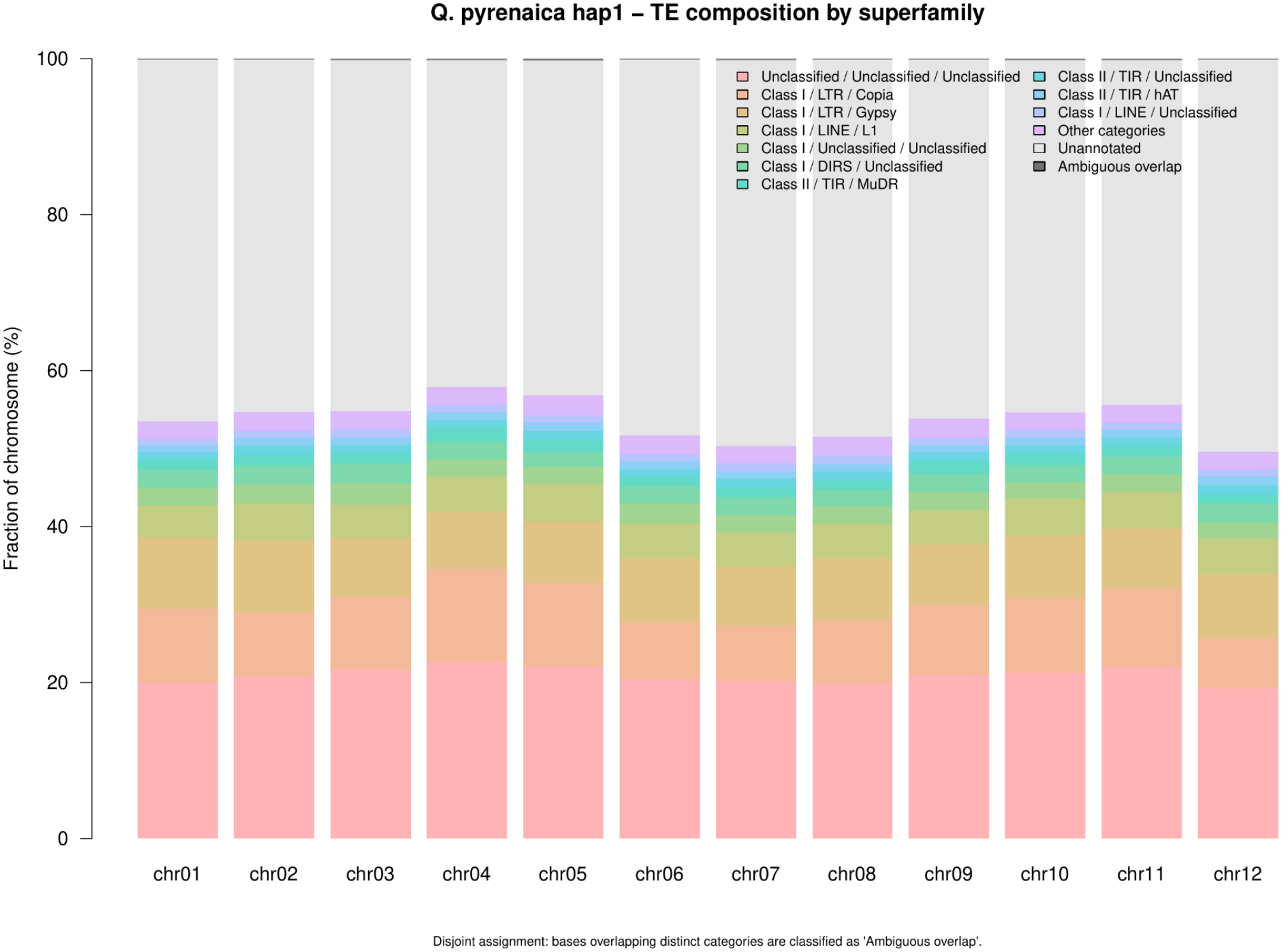
Chromosome-level TE composition of *Q. pyrenaica* haplotype 1. Stacked bars show TE coverage as a percentage of total chromosome length at the superfamily level. The ten most abundant categories are displayed separately, with the remaining categories grouped as “Other categories”; non-TE sequences complete each bar to 100%. “Ambiguous overlap” denotes bases covered by annotations from different categories.

Across the 12 chromosome-scale sequences, EuGene predicted 51,343 genes for haplotype 1 (46,110 mRNA features and 5,233 non-coding RNA loci) and 50,615 for haplotype 2 (46,196 mRNA features and 4,419 non-coding RNA loci; Table 3). The non-coding RNA loci included rRNA, tRNA and other ncRNA genes. Including the unplaced sequences (chr0) brought the totals to 65,629 genes (51,882 predicted mRNAs) for haplotype 1 and 55,146 genes (46,482 predicted mRNAs) for haplotype 2. BUSCO analysis of the chr0 included predicted protein set recovered 96.9% of viridiplantae_odb10 markers as complete in haplotype 1 (95.3% single-copy and 1.6% duplicated) and 97.5% in haplotype 2 (94.4% single-copy and 3.1% duplicated). Of these predicted proteins, 49,252 (94.93%) in haplotype 1 and 44,056 (94.78%) in haplotype 2 received at least one functional annotation (Table 4). InterProScan annotated 46,397 (89.43%) and 42,966 (92.44%) proteins in haplotypes 1 and 2, respectively, eggNOG annotated 45,217 (87.15%) and 40,032 (86.12%), and E2P2 assigned enzymatic functions to 16,296 (31.41%) and 14,917 (32.09%).

**Table 3.** Structural annotation of the *Q. pyrenaica* reference genome assembly. In the annotation totals, chr0 denotes all unplaced sequences, including Chr0_RagTag and the other nonchromosomal scaffolds.

|  | **Haplotype 1** | **Haplotype 2** |
|---|---|---|
| Total no. of genes (mRNA, rRNA, tRNA, ncRNA) | 12 chr<br>51343 (46110, 1306, 579, 3348)<br>12 chr + chr0<br>65 629 (51882, 3035, 2047, 8665) | 12 chr<br>50,615 (46196, 552, 595, 3272)<br>12 chr + chr0<br>55 146 (46482, 1612, 619, 6433) |
| BUSCO protein | C:96.9%[S:95.3; D:1.6%]; F:2.6%; M:0.5%; n:425 | C:97.5%[S:94.4; D:3.1%]; F:2.4%; M:0.1%; n:425 |
| Psauron scores | 89.1 | 89.5 |

**Table 4.** Functional annotation of the *Q. pyrenaica* nuclear genome assemblies. Counts (n, %) are reported for all sequences (chromosomes 1–12 and all unplaced sequences) and for chromosomes 1–12 only.

| **Annotation method** | **Haplotype 1<br>All sequences** | **Haplotype 1<br>Chromosomes 1–12** | **Haplotype 2<br>All sequences** | **Haplotype 2<br>Chromosomes 1–12** |
|---|---|---|---|---|
| **No. of total predicted proteins** | 51,882 | 46,110 | 46,482 | 46,196 |
| **InterProScan** | 46,397 (89.43%) | 40,833 (88.56%) | 42,966 (92.44%) | 42,721 (92.48%) |
| **eggNOG** | 45,217 (87.15%) | 39,711 (86.12%) | 40,032 (86.12%) | 39,799 (86.15%) |
| **E2P2 (enzymes)** | 16,296 (31.41%) | 14,790 (32.08%) | 14,917 (32.09%) | 14,842 (32.13%) |
| **Total annotated proteins** | 49,252 (94.93%) | 43,579 (94.51%) | 44,056 (94.78%) | 43,797 (94.81%) |
| **Unannotated proteins** | 2,630 (5.07%) | 2,531 (5.49%) | 2,426 (5.22%) | 2,399 (5.19%) |

Chloroplast annotation with GeSeq identified 127 gene features representing 106 distinct gene names (79 protein-coding, 23 tRNA and four rRNA), with the difference reflecting duplicated copies and split coding regions (Figure 4).

## Conclusion

This study provides a haplotype-resolved nuclear genome assembly scaffolded to chromosome scale using a reference-guided approach and an annotated chloroplast sequence for *Q. pyrenaica.* Combined with population-level data and other species genomes, this resource could contribute to investigations of the genetic basis of local adaptation, reproductive isolation and introgression in European white oaks.

## Materials and Methods

### Biological material and sampling

A single tree of *Q. pyrenaica* was sampled on January 25, 2024, in the Dehesa Boyal de Horcajo de la Sierra, Comunidad de Madrid, central Spain (41.085447° N, 3.570114° W), at an elevation of 1,236 m above sea level (Figure 1). The sampling site is located at the latitudinal center of the species’ current distribution range, in a region without the close presence of other species of the Quercus section. The sampled individual stood in a small clearing within a communal wood pasture dominated by *Q. pyrenaica*. Remaining material from the sampled individual is stored at -80 °C and an herbarium voucher has been deposited in an international botanical reference collection (EMMA herbarium nb. 21590, Figure 1c). The provenance region, Sur de la Sierra de Guadarrama, has a mean annual temperature of 10.5 °C and annual precipitation of 809 mm. Regional soils are predominantly acidic, developed on Hercynian granitic substrates, and include humic and dystric Cambisols (Jiménez Sancho et al., 1998).

Occurrence records used for the distribution map (Figure 1) were obtained from GBIF (download dated 30 September 2026; https://doi.org/10.15468/dl.m9vaxu). Following manual screening for directly accessible geographic coordinates, 38,759 of the 55,381 downloaded occurrences were retained and mapped in QGIS v3.22.4.

To build the TE library, we sampled an admixed *Q. petraea/pubescens* individual from the mixed stand of Chassagne d’Onnens (beside Lake Neuchâtel, Switzerland), collected in spring 2025 (tree no. 249; Zimmermann et al., 2025). This individual is registered in public repositories under the BioSample accession SAMEA122115212.

### DNA extraction and sequencing

Single-molecule real-time long-read sequencing was performed at Gentyane Sequencing Platform (Clermont-Ferrand, France) with a PacBio Revio System Sequencer (Pacific Biosciences, Menlo Park, CA, USA). DNA was extracted from leaf buds (1 g) with the PacBio® Nanobind® HMW DNA extraction kit using the protocol "Isolating nuclei from plant tissue using TissueRuptor disruption" followed by the protocol "Extracting HMW DNA from plant nuclei using Nanobind® kits". A Femto Pulse (Agilent Technologies, Santa Clara, CA, USA) assay was used to assess the fragment size distribution. The SMRTBell library was prepared using a SMRTbell prep kit 3.0, following the “procedure and checklist -preparing whole genome and metagenome libraries using SMRTbell prep kit 3.0” protocol. Genomic DNA was sheared using a Megaruptor 3 (Diagenode) generating DNA fragments of approximately 20 kb. A Femto Pulse (Agilent Technologies, Santa Clara, CA, USA) assay was used to assess the fragment size distribution. Sheared genomic DNA was carried into the enzymatic reactions to remove the single-strand overhangs and to repair any damage that may be present on the DNA backbone. An A-tailing reaction followed by the barcoded overhang adapter ligation was conducted to generate the SMRT Bell templates. After nuclease treatment, the sample was then size-selected for fragments above 10 kb using the LightBench® (Yourgene Health). The sample was thereafter purified with 1X SMRTbell cleanup beads to obtain the final libraries around 20 kb. The SMRTBell library was quality inspected on a Femto Pulse (Agilent Technologies) and quantified with Qubit dsDNA HS reagent Assay kit (Life Technologies). A ready-to-sequence SMRTBell Polymerase Complex was created using a Revio Polymerase kit (PacBio). The PacBio Revio instrument was programmed to load a 320 pM library and sequenced the sample with Revio Sequencing plate (Pacific Biosciences), acquiring a movie of 24 hours per SMRTcell.

### Genome assembly

Genome assembly and quality control analyses were performed using the Asm4pg workflow v2.0.0 (https://forge.inrae.fr/asm4pg/GenomAsm4pg/), a fully automated Snakemake-based pipeline (Mölder et al., 2021) designed for efficient long-read genome assembly in pangenomic contexts and the automated generation of R Markdown summary reports. Contig statistics, assembly BUSCO, LAI and telomeric-repeat analyses were calculated on the complete contig sets before reference-guided scaffolding, including contigs subsequently retained among the unplaced sequences. Genome size and heterozygosity were estimated using Jellyfish v2.3.0 (Marçais & Kingsford, 2011) and GenomeScope v2.0 (Ranallo-Benavidez et al., 2020; Vurture et al., 2017). For the k-mer analysis, PacBio HiFi reads (approximately 39-fold coverage) were supplied in FASTA format to Jellyfish. Canonical 21-mers were counted, and a k-mer frequency histogram with a bin width of 1 was supplied to GenomeScope, using k = 21 and ploidy = 2. PacBio HiFi reads were assembled using hifiasm v0.24.0-r703 (Cheng et al., 2021, 2022, 2024), producing a diploid assembly resolved into two haplotypes. Redundant haplotigs and assembly overlaps were identified and removed using the purge_dups python script v1.2.5 (Guan et al., 2020).

GC content was calculated as (G + C)/(A + C + G + T) for the 12 nuclear chromosomes of each haplotype, excluding unplaced sequences and ambiguous bases. Corresponding chromosomes were aligned pairwise with NUCmer v4.0.0rc1 (--maxmatch -c 500 -b 500 -l 100) (Marçais et al., 2018), with haplotype 1 as the reference and haplotype 2 as the query. One-to-one alignments were retained with delta-filter -1, and their reference and query coordinates were extracted with show-coords -rTH. For each haplotype separately, overlapping alignment intervals were merged and intersected with non-overlapping 1-Mb windows in that haplotype’s own coordinates; terminal windows used their actual length. Alignment coverage was calculated as 100 times the number of bases covered by this interval union within a window divided by the window length. This measures assembly-to-assembly alignment coverage, not sequencing-read coverage. Substitutions were extracted from the same filtered alignments with show-snps -CrlTH. Only records with A, C, G or T in both assemblies were retained, excluding indels and ambiguous base calls, and repeated reference positions were counted once. For each haplotype 1 window, substitution divergence was calculated as 100 times the number of distinct substitution positions divided by the length covered by the union of reference alignment intervals. The denominator is an interval-span measure, not a count of gap-free alignment columns. In Figure 3, divergence is shown only for windows with at least 50% alignment coverage; other windows are grey. The overall substitution percentage was calculated from the summed counts and covered lengths across all windows with alignment, without applying this display threshold.

Assembly contiguity was evaluated using contig length distributions and N50 statistics computed with GenomeTools v1.5.9 (Gremme et al., 2013) and QUAST v5.2.0 (Gurevich et al., 2013). Genome-wide k-mer profiles were generated using meryl and Merqury v1.3 (Rhie et al., 2020) to assess assembly completeness and consistency with the sequencing reads. Consensus sequence accuracy and base-level error rates were also estimated with Merqury based on comparisons between HiFi read k-mers and the assembled genomes. Gene space completeness was evaluated using BUSCO v5.7.1 (Manni et al., 2021) with the eudicots_odb10 (release dated 2024-01-08) lineage dataset (n = 2326). Telomeric repeats were identified using the FindTelomeres Python script https://github.com/JanaSperschneider/FindTelomeres. The assembly quality of long terminal repeat retrotransposons was assessed by detecting candidate LTR retrotransposons with LTR_FINDER (Xu & Wang, 2007) followed by filtering and curation using LTR_retriever v3.0.1 (Ou & Jiang, 2018), allowing the calculation of the LTR Assembly Index (LAI) (Ou et al., 2018).

### Reference-guided scaffolding

Following contig assembly with Asm4pg, chromosome-scale scaffolding was performed with RagTag v2.1.0 (Alonge et al., 2022), using a reference-guided approach. The reference genome required for this step was assembled in this study from publicly available data underlying [dhQueRobu3.1](https://www.ncbi.nlm.nih.gov/datasets/genome/GCF_932294415.1/), the current NCBI reference assembly for *Q. robur* (Biosample SAMEA9089039, Darwin Tree of Life project). PacBio HiFi reads (ERR8282824, ERR8373983, ERR9682742, ERR9718776) and Hi-C data (ERR8097160) were assembled with Asm4pg in Hi-C mode for scaffolding purposes only. This approach leverages improved Hi-C integration in recent hifiasm versions together with explicit Hi-C scaffolding via yahs (Zhou et al., 2023). The resulting haplotype-resolved assembly (haplotype 1) was used as the reference to order and orient *Q. pyrenaica* contigs into chromosome-scale scaffolds. Contigs not placed by RagTag were concatenated into Chr0_RagTag; contigs assigned to nonchromosomal reference scaffolds were retained separately. The two *Q. pyrenaica* haplotypes were scaffolded separately against the same *Q. robur* reference. This approach assumes sufficient conservation of chromosome structure between the species. Long contigs retain within-contig sequence information, but the ordering and orientation of contigs depend on the reference and do not independently validate lineage-specific chromosome rearrangements. Translocations spanning multiple contigs may be only partly resolved, even when breakpoint signals remain detectable. Accordingly, structural comparisons involving scaffold joins should be interpreted cautiously.

The haplotype assemblies were compared in D-GENIES (Cabanettes & Klopp, 2018), with haplotype 1 as the target and haplotype 2 as the query. Query sequences were split during preprocessing and aligned with Minimap2 v2.28-r1209 (Li, 2018) using -t 4 -f 0.02 to generate the dotplot (Figure 2).

### Structural and functional annotation

Structural gene annotation was performed independently on both haplotypes of *Q. pyrenaica* using the Eugene annotation pipeline (Carrere et al., 2023; Sallet et al., 2019), based on transcript evidence from publicly available RNA-seq datasets and protein homology to curated plant proteomes, including *Quercus* reference proteomes. The public RNA-seq datasets used were ERR1981077, ERR359850, ERR359851, ERR359854, ERR6723893, SRR22815341, SRR5410765, SRR7898318 and SRR9937096. They were selected to span leaf, root, bud and wood tissues and contrasting conditions, including stress and dormancy, across related oak species. Gene prediction models were trained using Helixer (Holst et al., 2026). Combined transcript and protein evidence supports gene prediction, but the lack of individual-specific RNA-seq may limit the recovery or validation of lineage-specific or condition-specific transcripts. Prior to annotation, genome assemblies were soft-masked for repetitive elements using RED (Girgis, 2015) and LTRharvest (Ellinghaus et al., 2008), as implemented by default in the Eugene pipeline. Annotation outputs included protein-coding genes, rRNA, tRNA, and other non-coding RNA loci. Annotation completeness was assessed at the protein level using BUSCO v5.6.1 with the *viridiplantae_odb10* dataset (n = 425). Psauron (Sommer et al., 2025) scores were 89.1 and 89.5 for haplotypes 1 and 2, respectively. Assembly and protein completeness assessments were performed separately and used different BUSCO lineage datasets. Their percentages therefore describe recovery of different marker sets and should not be interpreted as directly equivalent measures.

Functional annotation was performed using InterProScan v5.64-96.0 (Jones et al., 2014; Quevillon et al., 2005) to identify domains and motifs in the 51,882 and 46,482 predicted proteins from haplotypes 1 and 2, respectively, including all unplaced sequences. The eggNOG-mapper V2.1.12 (Cantalapiedra et al., 2021) was used together with the eggNOG v5 genomes and functional databases of orthologs groups (OGs) (Huerta-Cepas et al., 2019). Finally, the Ensemble Enzyme Prediction Pipeline (E2P2) V3c8cbc2 identified the enzyme codes associated with the *Q. pyrenaica* proteins (https://github.com/carnegie/E2P2) (Chae et al., 2014).

### Transposable elements annotation

A reference *de novo* transposable element (TE) consensus library was generated from the genome assembly of the admixed *Quercus petraea/pubescens* individual QpubCR described above (https://doi.org/10.57745/PH1MMQ). This assembly was generated with Asm4pg using the same procedure as for the *Q. pyrenaica* specimen. For the PanGenOak project, which encompasses eight European white oak species including *Q. pyrenaica* presented here, this de novo TE library was generated to provide a shared annotation resource. The donor was selected on the basis of preliminary evidence of admixture between *Q. petraea* and *Q. pubescens*, with the aim of sampling diverse TE families and reducing the computational and experimental cost of separate libraries. This means that potentially not all species-specific TE families are represented, and a library derived specifically from *Q. pyrenaica* could recover additional elements.

The TE library was constructed using the TEdenovo pipeline (Flutre et al., 2011) from REPET package v3.0 (https://urgi.versailles.inra.fr/Tools/REPET). During TEdenovo’s step 3, repetitive high-scoring segment pairs (HSPs) identified by BLAST were clustered using Grouper (Quesneville et al., 2003). TE consensus sequences were subsequently classified with PASTEC v2.0 (Hoede et al., 2014), based on the Repbase v30.01 (Jurka et al., 2005), Pfam v37.2 (Finn et al., 2014), GyDB v2.0 (Llorens et al., 2011), RexDBv4.0 (Neumann et al., 2019) and Eukaryota rRNA (GenBank) reference libraries. To reduce redundancy, the TEannot pipeline (Quesneville et al., 2005) was first applied following the procedure described by Jamilloux et al., 2016, using the TEdenovo-derived consensus library to retain only consensus sequences supported by at least one full-length copy (FLC) annotated in the genome. A second TEannot run was then performed using this filtered FLC consensus library to produce the final TE genome annotation.

Transposable elements from the *Q. pyrenaica* genome haplotype 1 were then annotated using the TEannot pipeline (Quesneville et al., 2005) with this *Quercus petraea/pubescens*–derived TE consensus library. TE annotations and aligned fragments were counted as match and match_part features in the GFF, respectively, and TE families as distinct Target identifiers. TE coverage was calculated from the union of annotated match_part intervals, merging overlapping or adjacent fragments and leaving gaps between fragments uncovered. The same union was used for chromosome-level statistics (Table 2; Figure 5) and the 1-Mb Circos track (Figure 3), with total chromosome length or actual window length, including Ns, as the denominator. For TE composition, each base was counted once within its category or assigned to “Ambiguous overlap” when annotations from different categories overlapped.

### Chloroplast assembly and annotation

PacBio HiFi reads were subsampled with SeqKit v2.13.0 (seed 42) to an estimated 20-fold nuclear coverage, assuming a nuclear genome size of 810 Mb. (Shen et al., 2024) The chloroplast genome was assembled in plastid-only mode with Oatk v1.0 (Zhou et al., 2025) using k = 1001, a syncmer coverage cutoff of 200 and the embryophyta plastid profiles from OatkDB v20230921. The resulting sequence was annotated with GeSeq v2.03 (Tillich et al., 2017) using Chloë v0.1.0 (Small et al., n.d.), tRNAscan-SE v2.0.7 (Chan et al., 2021) and BLAT-based rRNA annotation (Kent, 2002). Gene names were counted separately from annotation features to distinguish distinct genes from repeated copies and split features.

## Data availability

### European Nucleotide Archive

The sequencing data and haplotype assemblies of *Q. pyrenaica* individual QpyrPM are available through the European Nucleotide Archive (ENA) umbrella project PRJEB128438. The sequenced individual is registered under BioSample accession SAMEA121984293 (ENA sample accession ERS29488839; sample alias: QpyrPM). Raw PacBio HiFi sequencing reads are available under run accession ERR16904215 within project PRJEB110096. The haplotype 1 and haplotype 2 assemblies are deposited under assembly accessions GCA_990121743.1 (BioProject PRJEB128441) and GCA_990121843.1 (BioProject PRJEB128440), respectively.

Sequencing data for *Q. pubescens* are available at the European Nucleotide Archive under project accession PRJEB110096. The sequenced individual for the TE library is registered under BioSample accession SAMEA122115212 (sample alias: QpubCR). Raw PacBio HiFi sequencing reads are available under accession ERR16980058. The haplotype 1 and haplotype 2 assemblies of this TE-library donor individual are deposited under assembly accessions GCA_990126037.1 (BioProject PRJEB129238) and GCA_990125762.1 (BioProject PRJEB129239), respectively.

### Annotation data

Structural, functional and transposable element annotations are available at doi: https://doi.org/10.57745/Q5D6UE

The de novo TE consensus library used to annotate *Q. pyrenaica* is available as Qpub_FLC_withoutPHG_refTEs.fa in version 1.0 of the RepetDB dataset for *Q. petraea/pubescens* (Confais, 2026). This dataset also provides Qpub_TEannotGr2_refTEs.gff, which contains TE annotations of the donor genome, distinct from the TE annotations generated for *Q. pyrenaica*.

These data are released prior to the full comparative genomic analyses as part of the ongoing European white oak pangenome project PanGenOak. In accordance with the Toronto Statement on prepublication data sharing (Toronto International Data Release Workshop Authors, 2009), the authors reserve the right to publish the first analyses of the complete dataset.

### Code availability and use of AI

All scripts, configuration files, and parameters used in this study are available at https://doi.org/10.57745/S0ND7F. We used generative AI tools to assist with grammatical and syntactic revisions to the manuscript. We also used these tools to generate, review, and revise a few portions of the code and to assist with its documentation. The authors take full responsibility for the scientific content of the manuscript, including the analyses, interpretations, and conclusions.

## Acknowledgements

We acknowledge the GENTYANE platform (INRAE Clermont-Ferrand; DOI: 10.15454/1.5572409592543596E12) for NGS data production support and the Genotoul bioinformatics platform (Toulouse Midi-Pyrénées, Bioinfo Genotoul, DOI: 10.15454/1.5572369328961167E12) for providing computational resources. We thank Christophe Plomion and Olivier Lepais for careful reading and helpful comments on the manuscript, and René Graf for help in field and laboratory work. TE annotation was carried out using the URGI bioinformatics facility (DOI: 10.15454/1.5572414581735654E12) and was supported by the French government through the National Research Agency (ANR), as part of the France 2030 program for research infrastructure (EQUIPEX+), reference ANR-21-ESRE-0048 as well as Phenome-Emphasis (ANR-11-INBS-0012).

This work was funded by the EVOLTREE network through an Opportunity Call.

## Author contribution

Conceptualisation: M. Valbuena-Carabaña, E. Saez-Laguna, L. Duvaux.

Funding acquisition: C. Rellstab, M. Valbuena, E. Saez-Laguna, L. Duvaux.

Data curation and formal analysis: F. Couturier, C. Cravero, I. Lesur, J. Confais, L. Piat, W. Marande.

Investigation (data production): E. Belmonte.

Resources (sampling): C. Rellstab, M. Valbuena-Carabaña.

Supervision: L. Duvaux.

Writing original draft, review and editing: F. Couturier, with support of all authors.

